# Exploring Protein Conformational Pathways through Intrinsic Dynamics: ANM-LD Path, an Anisotropic Network Model with Langevin Dynamics

**DOI:** 10.64898/2026.11.28.769842

**Authors:** Burcu Aykac Fas, Ahmed Selim Uzum, Zeynep Erge Akbas Buz, Berat Kaskaloglu, Ozge Duman, Yigit Kutlu, Turkan Haliloglu

## Abstract

Understanding protein conformational transitions is essential for elucidating molecular mechanisms and functional regulation. ANM-LD combines anisotropic network model (ANM)-guided deformations with all-atom Langevin dynamics (LD) to generate physically grounded transition pathways between functional states. Here, we present ANM-LD Path, an accessible implementation of this approach, available as a Google Colab notebook and Python package. The method iteratively deforms structures along ANM modes toward a target state, interleaving short LD relaxation cycles to refine conformations and evaluate molecular interactions. Expanding previous applications, we demonstrate the applicability of ANM-LD across seven proteins spanning diverse architectures, sizes, and types of conformational transitions. For three of these proteins, adenylate kinase, sarco/endoplasmic reticulum Ca(2+)-ATPase 1a, and the adenosine A1 receptor, representing hinge-bending closure, cytosolic domain reorganization, and transmembrane helical rearrangement, respectively, we further compare bidirectional pathways with conformational predictions from eight deep-learning (DL) approaches. While DL models have the potential to sample broad conformational diversity, their coverage of intermediate conformations along specific ANM-LD pathways varies considerably, and sampled structures generally lack temporal ordering. In contrast, ANM-LD Path generates continuous, directional, and mechanistically plausible pathways between specified functional states. This establishes ANM-LD Path as an accessible, interpretable, physics-based tool for investigating protein conformational transitions, complementary to DL-based sampling.

## INTRODUCTION

In the conformational landscape of proteins, transitions between thermodynamically stable states, described as conformational transition pathways, are central to understanding biological function. Gaining detailed insight into these transitions may provide a route to understanding molecular mechanisms, diseases caused by mutation-induced disrupted functional motions, or even dysfunctional molecules. Over the years, the complexities of conformational transition dynamics have been explored by a spectrum of strategies, from purely computational methods to integrative pipelines that fuse multiple computational and experimental modalities. While molecular dynamics (MD) simulations provide atomistic detail for exploring protein motions, biologically relevant conformational transitions often remain challenging to capture due to their long timescales, even though enhanced sampling techniques such as metadynamics, umbrella sampling, and adaptive biasing can partially alleviate these limitations (Maximova et al., 2016; Hénin et al., 2022; Zhu et al., 2026). These approaches further rely on predefined collective variables (CVs) to guide sampling, yet the identification of appropriate CVs remains non-trivial and often empirical (Li and Ma, 2025). Recent advances in machine learning have made the automated discovery of collective variables an active field in its own right (Mehdi et al., 2024; Zhu et al., 2026), with deep-learning approaches showing promise in identifying optimal reaction coordinates (Liu et al., 2025), yet such methods still require extensive training data and may not generalize across proteins with distinct architectures or energy landscapes.

Beyond simulation based methods, several approaches have been developed to generate conformational transition pathways by explicitly considering the underlying energy landscape. Minimum-action and string-based formalisms identify least-action paths or minimum-energy pathways between specified end states, providing ordered descriptions of conformational transitions (E et al., 2002; Franklin et al., 2007; Koehl et al., 2024; Sega and Salvalaglio, 2026). Path-sampling strategies, such as transition-path sampling (Bolhuis et al., 2002; Jung et al., 2023) and weighted ensemble simulations (Zuckerman and Chong, 2017; Chong and Zuckerman, 2025), generate ensembles of transition trajectories while preserving the underlying dynamics. Despite their methodological rigor, these approaches can require extensive sampling, careful parametrization, or computationally demanding optimization, which may limit their routine application to large systems and exploratory conformational analyses.

Elastic network models (ENMs) have been particularly effective in connecting protein structural architecture to collective conformational motions. Their low-frequency global modes often capture large-scale structural rearrangements associated with biological function (Haliloglu and Bahar, 2015; Krieger et al., 2020). Numerous hybrid simulation frameworks have leveraged these modes to explore conformational transitions (Kim et al., 2002, 2005; Maragakis et al., 2005; Zheng et al., 2007; Isin et al., 2008; Kantarci-Carsibasi et al., 2008; Kirillova et al., 2008; Yang et al., 2009; Feng et al., 2009; Ho et al., 2012; Gur et al., 2013; Das et al., 2014; Uyar et al., 2014; Bernardi et al., 2015). More recent approaches include MinActionPath2 (Koehl et al., 2024), which analytically solves the equations of motion on a simplified two-well ENM energy surface, and eBDIMS (Orellana et al., 2016, 2019) and its optimized implementation, eBDIMS2 (elastic network-driven Brownian Dynamics Importance Sampling; Scaramozzino et al., 2026), which employ biased Brownian dynamics on an elastic network. Another hybrid strategy, AWE-PATH (ANM-guided Weighted Ensemble generation of PATHS; Bogetti et al., 2026), uses adaptive ANM pathways as progress coordinates to guide weighted-ensemble molecular dynamics. In contrast, ANM-LD generates atomistic-resolution pathways by interleaving short all-atom Langevin dynamics (LD) relaxation steps within successive ANM mode-guided deformation cycles, yielding continuous and mechanistically plausible structural routes between functional states.

Along, AlphaFold2 and other deep learning (DL)-based structure prediction models have transformed static protein structure prediction but continue to face challenges in capturing alternative conformational states. AF-based models tend to over-stabilize a single fold and underestimate conformational heterogeneity, particularly in fold-switching and allosteric proteins (Chackravarty, 2025). Conformational sampling frameworks such as AFCluster (Wayment-Steele et al., 2024), AFSample2 (Kalakoti and Wallner, 2025) and its AlphaFold3 implementation, AFSample3, (Kalakoti and Wallner, 2026), AlphaFlow (Jing et al., 2024), BioEmu (Lewis et al., 2025), CFold (Bryant and Noé, 2024), and the Molecular Dynamics (MD) conditioning of Boltz-2 (Passaro et al., 2025) attempt to enhance conformational diversity through modified inputs, alternative sampling strategies, training on MD-derived data, or training on a conformational split of the PDB. However, reliably predicting functionally relevant alternative states remains an open challenge: AlphaFold-based protocols, including those using curated inputs or shallow MSAs, can remain biased toward conformations seen in training (Swapna et al., 2025).

Building on the long-standing use of elastic network models to approximate intrinsic collective motions, ANM-LD combines the ANM, which identifies low-frequency modes and prioritizes directions toward the target state, with short all-atom Langevin Dynamics (LD) simulations that iteratively relax ANM-guided deformations. Successive displacements along selected ANM modes are followed by brief implicit-solvent LD simulations, generating locally relaxed intermediates that collectively trace a transition pathway between functional states (Figure 1). These pathways provide physically plausible sequences of structural rearrangements, supported by established structural and mechanistic knowledge and by experimental evidence (Yang et al., 2018; Acar et al., 2020; Ersoy et al., 2023). Exploiting proteins’ intrinsic dynamics, they offer mechanistic insight into conformational transitions and identify regions of coordinated motion that can guide the selection of collective variables for subsequent high-resolution. Here, we present ANM-LD Path as a streamlined and accessible implementation of the ANM-LD methodology, available both as a user-friendly Google Colab notebook and as a standalone Python package, supported by a comprehensive GitHub repository (links provided in the Data Availability section). It takes two structures of the same protein, either experimental or high-confidence predicted models, as input and returns a trajectory of relaxed all-atom intermediates between them. As in addition to the validity shown in (Yang et al., 2018; Acar et al., 2020; Ersoy et al., 2023), we here demonstrate its use also on seven systems and compare the conformational transition pathways with the nine recent DL predicted structures for three of these. DL predictions are with baseline structure predictors applied without diversity enhancement, MSA-modification methods that perturb evolutionary inputs, and generative models informed by MD data.

**Figure 1.**
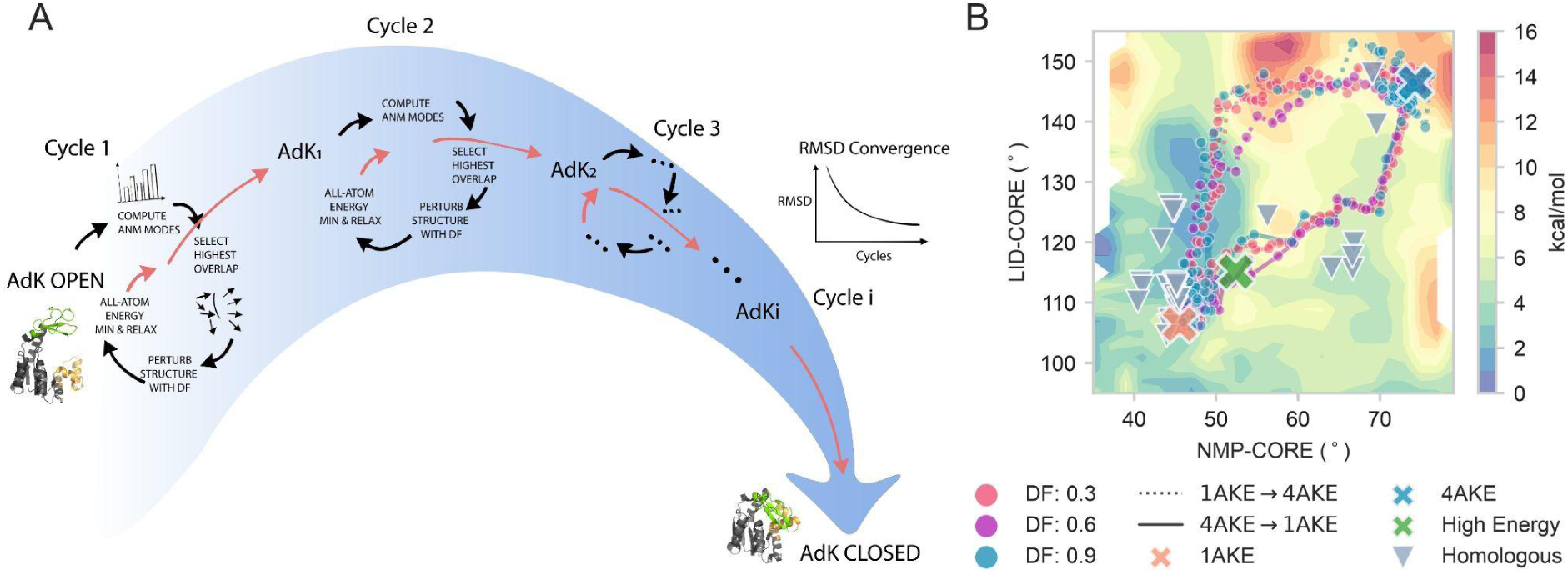
ANM-LD Path methodology and sample transition pathways for AdK. (A) Schematic of the iterative ANM-LD algorithm. At each step, the ANM mode with the highest overlap with the displacement toward the target state is selected and used to deform the current structure; the deformed structure is then relaxed by a short all-atom Langevin dynamics cycle in implicit solvent, and the mode decomposition is recomputed for the next iteration. The procedure is illustrated for the open (4AKE) to closed (1AKE) transition of adenylate kinase. (B) Projection of ANM-LD Path trajectories onto the conformational space defined by the NMP–CORE and LID–CORE angles. Trajectories are shown for both directions, closed-to-open (1AKE→4AKE, dotted lines) and open-to-closed (4AKE→1AKE, solid lines), and for three deformation factors (DF 0.3, 0.6, and 0.9; pink, magenta, and blue, respectively), illustrating the effect of step size on pathway sampling. The background free energy landscape was derived from atomistic molecular dynamics simulations (Beckstein et al., 2009; Seyler et al., 2014). The orange and blue cross markers indicate the experimental closed (1AKE) and open (4AKE) states, respectively; gray triangles mark homologous AdK structures, mapped onto the same landscape, and the green cross marker indicates the experimentally characterized high-energy conformation reported by Stiller et al. (2022). For structures from organisms other than E. coli, collective variables were computed from structurally aligned regions following global pairwise sequence alignment (Needleman–Wunsch; Biotite, Kunzmann & Hamacher, 2018).

Rather than direct benchmarking, these comparisons aim to highlight the complementarity between physics-based and data-driven approaches. In this context, ANM-LD Path offers a way to generate continuous, energetically relaxed, mechanistically plausible conformational transition pathways that may serve as a physically grounded reference against which deep learning-derived conformations can be positioned and interpreted.

## RESULTS

### ANM-LD Path Captures Transition Pathways Across Diverse Systems

To establish the breadth and robustness of ANM-LD Path, we applied it to a total of seven protein systems spanning a wide range of sizes, architectures, and conformational transition types (Supplementary Table 1). These include neurofibromin isoform 2 (NF1; 7PGT→7PGR, Naschberger et al., 2021), α2-macroglobulin (A2M; 7O7L→7O7P, Luque et al., 2022), DNA-dependent protein kinase catalytic subunit (DNA-PKcs; 7K19→7K1N, Chen et al., 2021), and the Saccharomyces cerevisiae cell division control protein 48 (CDC48; 8DAR→6OPC, Lee et al., 2023; Cooney et al., 2019), together with three systems selected for detailed comparison with DL–based conformational sampling approaches: adenylate kinase (AdK; 4AKE→1AKE), sarco/endoplasmic reticulum Ca²⁺-ATPase 1a (SERCA1a; 1SU4→1T5S), and the adenosine A1 receptor (AA1R; 5N2S→6D9H).

Across all seven systems, ANM-LD Path generated trajectories progressing from one experimental end state toward the other, each intermediate derived from the previous one by a bounded deformation step, so that the path forms a connected sequence rather than an unordered set of conformations. Bidirectional simulations were performed, initiating from each functional end state. Multiple independent runs were performed in each direction; results for one representative trajectory per direction are presented, comprising ∼50-115 intermediates depending on the system. In that, final Cα RMSD to the target ranged from ∼1.2 Å for AdK and AA1R and ∼2.1-2.3 Å for SERCA1a to ∼2.6-7.4 Å for the large assemblies (DNA-PKcs, CDC48, NF1, A2M), initial Cα RMSD’s being in the range of ∼2.5–28.5 Å (Supplementary Table 1). Despite these differences in system size and in the nature of the transitions, from domain rearrangements in AdK to large-scale quaternary remodeling in A2M and CDC48, ANM-LD Path produced such trajectories in every case without requiring predefined collective variables, using a common parameter set for all systems except AA1R, where a reduced ANM cutoff radius was applied (see Methods).

### ANM-LD Path Trajectories in the Context of DL–Based Conformational Sampling

To place ANM-LD Path in the context of recent deep-learning (DL)-based conformational sampling approaches, we compared the conformational space spanned by ANM-LD pathways with the conformations predicted by eight DL approaches across three representative systems exhibiting distinct types of protein motion: adenylate kinase (AdK), characterized by hinge-bending domain rearrangements; SERCA1a, undergoing large-scale domain reorganization during its catalytic cycle; and the adenosine A1 receptor (AA1R), where activation involves coordinated transmembrane helical movements. For each system, ANM-LD Path simulations were initiated independently from both functional end states, generating pathways in the forward and reverse directions. DL predictions were obtained without template input in all cases, avoiding bias toward either experimentally determined end state.

For each system, conformations generated by ANM-LD Path and multiple DL-based methods were projected onto low-dimensional representations: free-energy landscapes derived from previous computational studies for AdK and AA1R, and Cα RMSD relative to the two functional end states for SERCA1a (Figures 2–4). Projecting both sets of conformations onto the same coordinates allows us to assess which regions of conformational space are sampled by each method and whether the resulting structures delineate a connected route between the end states or instead represent a dispersed collection of conformations. Across all three systems, ANM-LD Path trajectories progress directionally between the end states in these projections, whereas DL-based approaches show system-dependent coverage of the conformational space, without necessarily providing an ordered connection between the states. These comparisons highlight the complementary outputs of the two approaches: DL methods sample conformational diversity, potentially including alternative functional states, whereas ANM-LD Path provides a continuous, directional description of the structural route connecting specified functional states.

**Figure 2.**
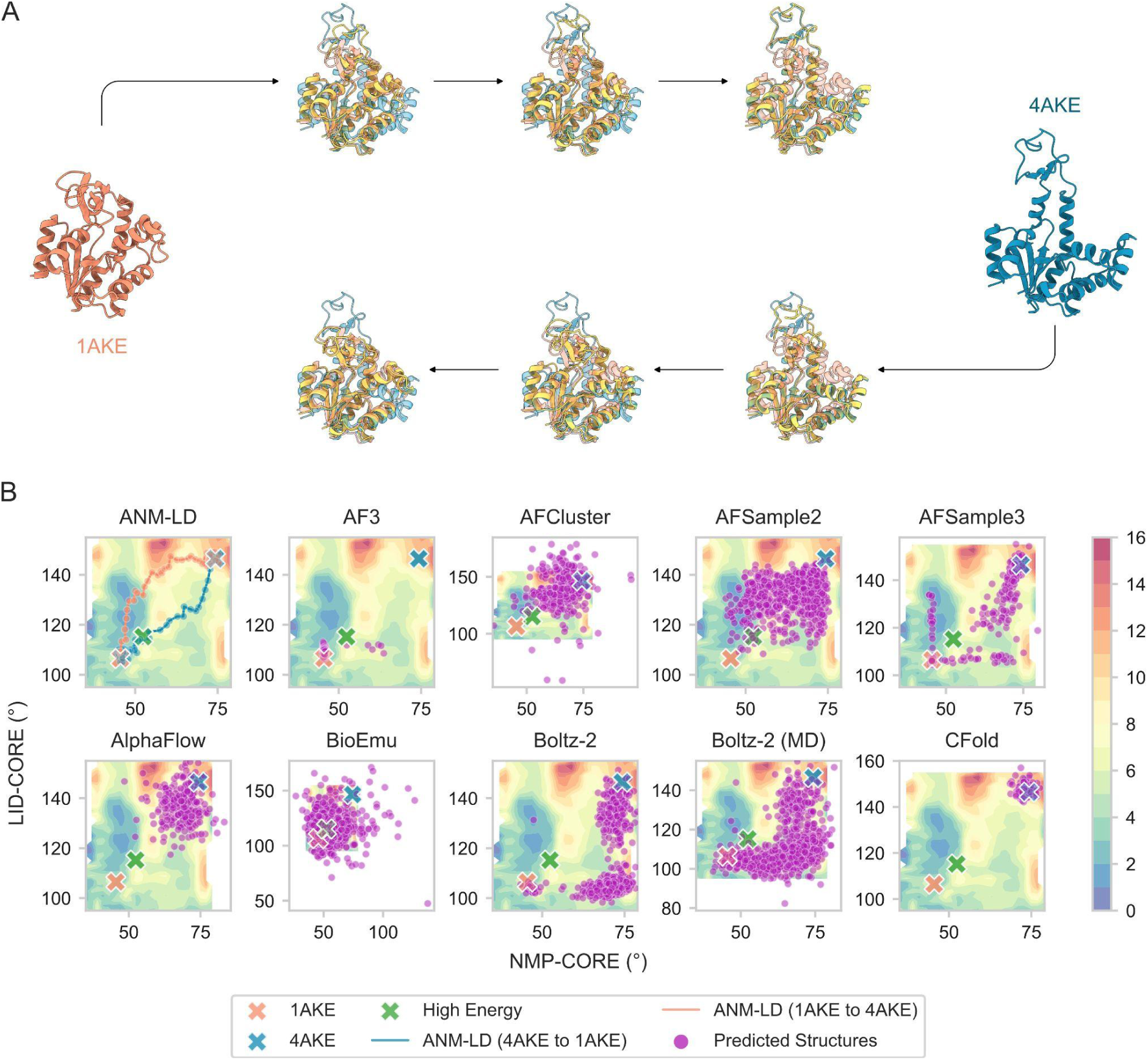
Conformational sampling of adenylate kinase (AdK) generated by ANM-LD Path and deep learning (DL)-based approaches. (A) Open (4AKE) and closed (1AKE) end states with three representative ANM-LD Path intermediates for each direction (top, 1AKE→4AKE; bottom, 4AKE→1AKE), superposed on the end states. (B) Projection onto the conformational landscape defined by the NMP–CORE (θNMP) and LID–CORE (θLID) angles; the background corresponds to the reference free energy landscape (FEL) derived from molecular dynamics simulations (Beckstein et al., 2009; Seyler et al., 2014), with the color scale given in kcal/mol. In (B), panels show, from left to right and top to bottom: ANM-LD Path, AF3, AFCluster, AFSample2, AFSample3, AlphaFlow, BioEmu, Boltz-2, Boltz-MD, and CFold. In the ANM-LD Path panel, the blue trajectory corresponds to the open-to-closed (4AKE→1AKE) transition and the orange trajectory corresponds to the closed-to-open (1AKE→4AKE) transition. Blue and orange crosses indicate the experimental open (4AKE) and closed (1AKE) states, and the green cross indicates the experimentally characterized high-energy AdK conformation reported by Stiller et al. (2022). Magenta circles show DL-predicted structures.

**Figure 3.**
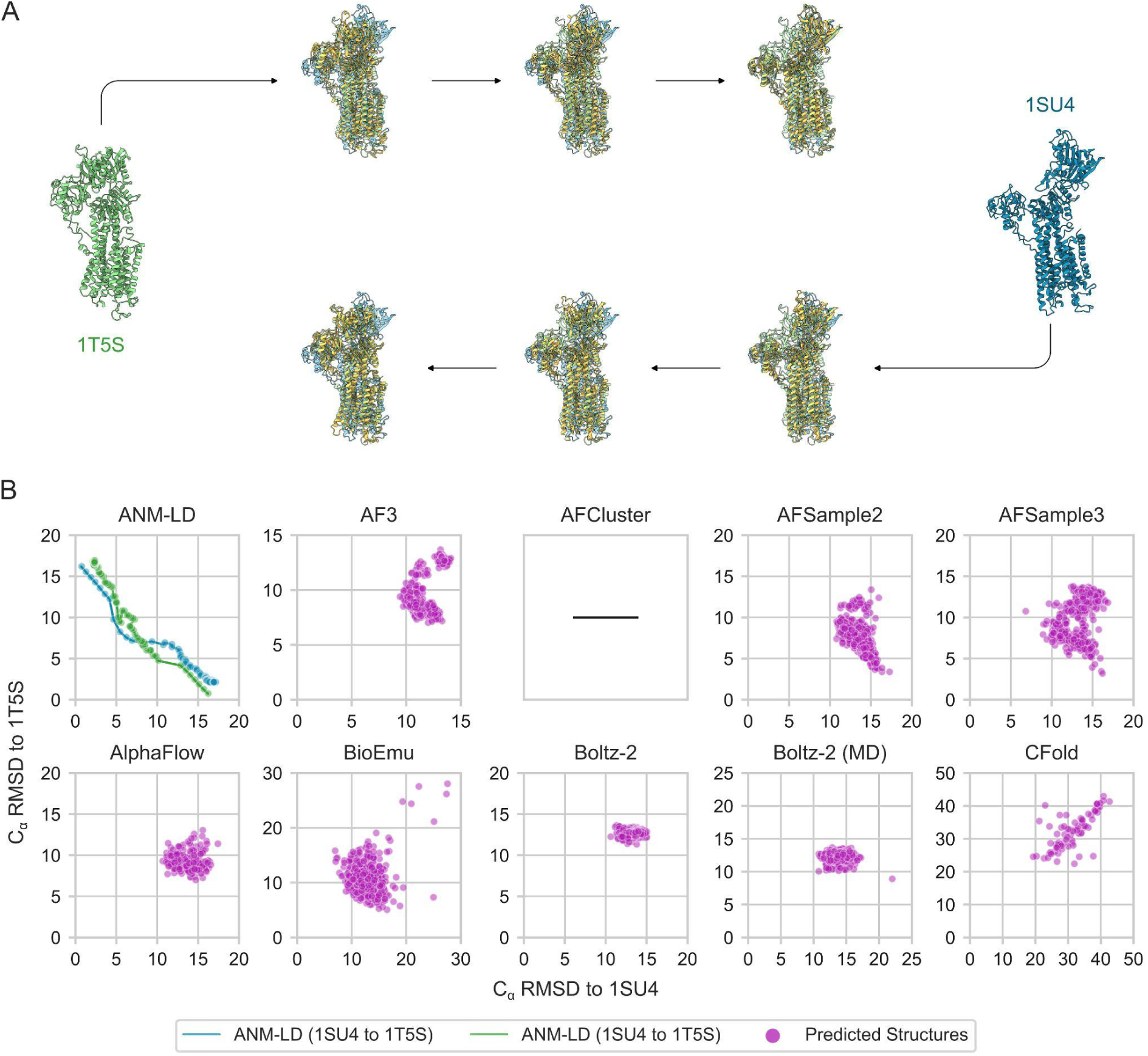
Conformational sampling of sarco/endoplasmic reticulum Ca^2+^-ATPase 1a (SERCA1a) generated by ANM-LD Path and deep learning (DL)-based approaches. (A) Open E1 (1SU4) and occluded E1·AMPPCP (1T5S) end states with three representative ANM-LD Path intermediates for each direction (top, 1T5S→1SU4; bottom, 1SU4→1T5S), superposed on the end states. (B) Cα RMSD to the initial state (1SU4, x-axis) versus Cα RMSD to the final state (1T5S, y-axis). In (B), panels show, from left to right and top to bottom: ANM-LD Path, followed by DL-based methods: AF3, AFCluster, AFSample2, AFSample3, AlphaFlow, BioEmu, Boltz-2, Boltz-MD, and CFold. No AFCluster predictions were obtained for this system, as the SERCA1a MSA could not be clustered. In the ANM-LD Path panel, the blue trajectory corresponds to the 1SU4→1T5S transition and the green trajectory corresponds to the 1T5S→1SU4 transition. Magenta circles show DL-predicted structures. Axis ranges differ between panels.

**Figure 4.**
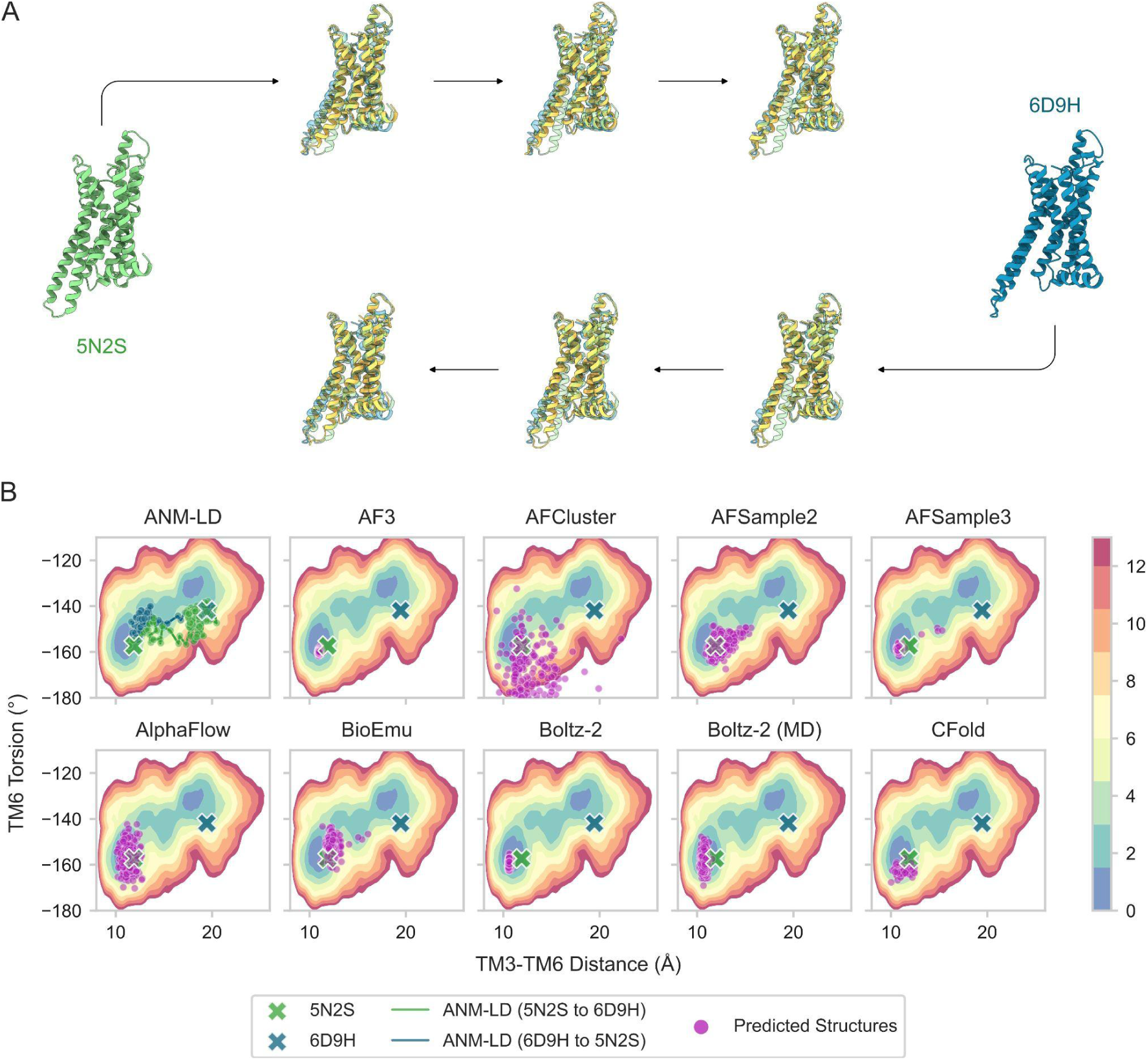
Conformational sampling of the adenosine A1 receptor (AA1R) generated by ANM-LD Path and DL-based approaches. (A) Inactive (5N2S; Cheng et al., 2017) and active (6D9H; Draper-Joyce et al., 2018) end states with three representative ANM-LD Path intermediates for each direction (top, 5N2S→6D9H; bottom, 6D9H→5N2S), superposed on the end states. (B) Projection onto the conformational landscape defined by the TM3–TM6 distance (x-axis) and TM6 torsion angle (y-axis); the background corresponds to the reference free energy landscape of Maria-Solano & Choi (2023), with the color scale given in kcal/mol, green and blue crosses indicate the inactive (5N2S) and active (6D9H) states, respectively. In (B), panels show, from left to right and top to bottom: ANM-LD Path, AF3, AFCluster, AFSample2, AFSample3, AlphaFlow, BioEmu, Boltz-2, Boltz-MD, and CFold. In the ANM-LD Path panel, the green trajectory corresponds to the 5N2S→6D9H transition and the blue trajectory to the 6D9H→5N2S transition. Magenta circles show DL-predicted structures.

### Adenylate Kinase (AdK)

E. coli adenylate kinase (AdK) undergoes a well-characterized open–closed conformational transition driven by hinge-bending motions of the LID and NMP domains relative to the CORE domain (Henzler-Wildman et al., 2007). Owing to its well-defined conformational landscape and established reaction coordinates, AdK has become a canonical benchmark for evaluating methods that model conformational transitions. ANM-LD Path was applied to the transition between the open (PDB: 4AKE; Müller et al., 1996) and closed (PDB: 1AKE; Müller & Schulz, 1992) states, with independent simulations initiated from both end states. Conformational progression was characterized using the NMP–CORE and LID–CORE angles, computed from centers of geometry of selected Cα atoms following established definitions (Beckstein et al., 2009; Seyler et al., 2014).

Multiple independent runs were performed in each direction; results for one representative trajectory per direction are presented, comprising ∼50–60 intermediates and reaching final Cα RMSD values of ∼1.2 Å (open→closed) and ∼1.0 Å (closed→open). The resulting intermediates were projected onto a two-dimensional free energy landscape defined by the NMP–CORE and LID–CORE angles, derived from atomistic MD simulations (Beckstein et al., 2009; Seyler et al., 2014). The two directions traverse distinct regions of the landscape: the closed-to-open transition proceeds through a high-LID corridor, whereas the open-to-closed transition follows a lower-energy diagonal route that passes close to the experimentally characterized high-energy conformation (Stiller et al., 2022) and to several homologous AdK structures (Figure 1B). This directional asymmetry is consistent with the multiplicity of transition routes reported for AdK in previous simulation studies. Trajectories generated with different deformation factors (DF 0.3–0.9) follow closely overlapping routes within each direction, indicating that the pathway is determined primarily by the intrinsic mode structure rather than by the step size. Despite stochastic fluctuations between independent runs, all trajectories remain confined to physically plausible regions of the landscape, avoiding high-energy barriers and converging toward the target basin. The ANM-LD intermediates show strong correspondence with homologous AdK structures mapped onto the same landscape (Figure 1). The position of the experimental high-energy conformation (Stiller et al., 2022) along the open-to-closed route is consistent with its proposed role as a short-lived intermediate along the transition.

To compare ANM-LD Path with recent deep learning–based conformational sampling approaches, conformations generated by AF3, AFCluster, AFSample2, AFSample3, AlphaFlow, BioEmu, Boltz-2, Boltz-MD, and CFold were projected onto the same free energy landscape (Figure 2). These methods reflect fundamentally different sampling principles: MSA-modification approaches (AFCluster, AFSample2, AFSample3) diversify predictions by perturbing evolutionary inputs, MD-informed generative models (AlphaFlow, BioEmu, Boltz-MD) drew on conformational distributions learned from simulation data, CFold is trained on a conformational split of the PDB that withholds alternative conformers, and baseline AF3 and Boltz-2 predictions represent dominant structural states without explicit diversity enhancement.

Among the DL methods, BioEmu and AFSample2 produced the broadest conformational coverage, populating intermediate regions between the open and closed basins. Boltz-MD sampled an L-shaped region extending from the closed basin along the lower edge of the landscape toward the open basin, whereas AlphaFlow concentrated near the open basin. AFCluster sampled predominantly in the upper region of the landscape near the open basin, while AFSample3 traced a narrow distribution along the landscape periphery. AF3 remained localized near the closed basin and CFold near the open basin, whereas Boltz-2 populated two main regions, near the open basin and along the lower edge of the landscape, with a few conformations near the closed basin. ANM-LD Path trajectories, by construction, trace a continuous route through the low-energy corridor between the functional states, providing a physically grounded scaffold along which DL-generated conformations can be positioned relative to the transition.

### Sarco/Endoplasmic Reticulum Ca^2+^-ATPase 1a (SERCA1a)

SERCA1a is a P-type ATPase that transports Ca²⁺ ions across the sarcoplasmic reticulum membrane through a series of large-scale conformational changes (Kobayashi et al., 2021). Among these, the transition from the open E1 state to the occluded E1 state — in which bound calcium ions become trapped within the transmembrane domain prior to phosphorylation — involves substantial remodeling of the cytosolic actuator (A), nucleotide-binding (N), and phosphorylation (P) domains that couple ATP hydrolysis to calcium transport (Orellana et al., 2016; Sørensen et al., 2004). ANM-LD Path was applied to this transition using the open E1 (PDB: 1SU4; Toyoshima et al., 2000) and occluded E1·AMPPCP (PDB: 1T5S; Sørensen et al., 2004) structures as endpoints, as in the open-to-closed headpiece transition examined by Orellana et al. (2016). Independent simulations were initiated from both end states. Conformational progression was monitored using the Cα RMSD to each endpoint.

Multiple independent runs were performed in each direction; results for one representative trajectory per direction are presented, comprising approximately 90 intermediates (1SU4→1T5S) and 115 intermediates (1T5S→1SU4), reaching final Cα RMSD values of ∼2.1 Å and ∼2.3 Å to the respective target states. The large starting RMSD (∼13 Å in both directions) reflects the magnitude of the conformational change involved, making SERCA1a a substantially more challenging system than AdK. Despite this, intermediates in both directions trace a continuous anti-diagonal in Cα RMSD space — decreasing RMSD to the target while increasing RMSD from the starting state — consistent with a directed transition (Figure 3B). Representative intermediates along both directions are shown in Figure 3A.

Conformations generated by DL-based methods were projected onto the same Cα RMSD space for comparison (Figure 3B). All methods produced scattered distributions without the directed anti-diagonal progression seen in ANM-LD Path trajectories. AFCluster could not be evaluated for this system, as the SERCA1a MSA could not be clustered successfully. Among the remaining methods, BioEmu exhibited the broadest conformational spread, with a few structures reaching high RMSD values from both endpoints, and CFold produced conformations with the highest RMSD from both states, suggesting sampling of highly divergent conformations. AFSample2 and AFSample3 sampled broadly, with a small number of conformations within ∼3–5 Å of 1T5S. AF3, AlphaFlow, Boltz-2, and Boltz-MD produced compact distributions without populating the transition region. Together, these results indicate that for the SERCA1a open-to-occluded transition, DL-based methods sample conformations at varying distances from the known end states, without indicating how these conformations are ordered along the transition.

### Adenosine A1 Receptor (AA1R)

The adenosine A1 receptor (AA1R) is a class A G protein-coupled receptor (GPCR) that undergoes a major conformational transition between inactive and active states, driven primarily by the outward displacement and rotation of transmembrane helix 6 (TM6), along with coordinated rearrangements of TM3 and intracellular loops (Cheng et al., 2017; Draper-Joyce et al., 2018). AA1R represents a particularly challenging system for pathway generation: the activation transition involves subtle yet highly coordinated helical rearrangements within a membrane environment, and the active state occupies a higher free energy basin relative to the inactive ground state, making it difficult to access for methods that sample based on statistical likelihood of observed structures. ANM-LD Path was applied to the transition between the inactive (PDB: 5N2S; Cheng et al., 2017) and active G protein-bound (PDB: 6D9H; Draper-Joyce et al., 2018) conformations, with independent simulations initiated from both end states. Given the compact helical architecture of AA1R, a reduced cutoff radius of 8 Å was used for ANM contact definition, in contrast to the 13 Å used for the other systems; parameter selection was guided by systematic parameter sensitivity analysis across deformation factor and cutoff combinations. Conformational progression was characterized using the TM3–TM6 distance and the TM6 torsion angle, following the collective variable definitions of the conformational energy landscape provided in (Maria-Solano & Choi, 2023).

Multiple independent runs were performed in each direction; results for one representative trajectory per direction are presented, comprising approximately 90 intermediates (5N2S→6D9H) and 65 intermediates (6D9H→5N2S), reaching final Cα RMSD values of ∼1.0 Å and ∼1.2 Å to the respective target states. Despite the relatively small global RMSD between the inactive and active conformations (∼2.6 Å), the transition involves substantial local helical remodeling. Intermediates projected onto the two-dimensional conformational energy landscape (Maria-Solano & Choi, 2023) trace continuous paths across the landscape in both directions (Figure 4). The inactive-to-active trajectory departs from the inactive basin, traverses the intervening region, and converges on the active state. The reverse trajectory retraces this region but settles near basin 2 rather than returning fully to the inactive basin, despite reaching a final Cα RMSD of ∼1.2 Å to 5N2S. This indicates that global structural similarity to the target is recovered while the TM6 torsion characteristic of the inactive state is only partially restored, a distinction visible in this two-dimensional projection but not in RMSD alone. The passage through basins 2 and 3 along the forward trajectory is consistent with the stepwise activation mechanism proposed for class A GPCRs, in which TM6 displacement is preceded by rearrangements at the TM3–TM6 interface (Maria-Solano & Choi, 2023), consistent with the generated intermediates.

None of the DL methods tested - AF3, AFCluster, AFSample2, AFSample3, AlphaFlow, BioEmu, Boltz-2, Boltz-MD - sampled the active basin (Figure 4). This is in contrast to the AdK case, where several DL methods populated intermediate regions of the landscape. The limited sampling of the active state by DL methods likely reflects the higher free energy of the active conformation, which is rarely populated in equilibrium and underrepresented in training datasets relative to the more stable inactive state. Among the DL methods, AFCluster showed the broadest conformational spread, mostly around and below the inactive basin, with only a few conformations extending toward the intermediate region, while AF3, AFSample2, AFSample3, BioEmu, Boltz-2, Boltz-MD, and CFold remained clustered near the inactive basin, with isolated BioEmu and AFSample3 conformations extending toward the intermediate region. AlphaFlow sampled a moderately broader region around the inactive state without reaching the active basin. For GPCR activation, a high-energy, membrane-embedded transition underrepresented in structural databases, DL-based ensemble sampling remained largely confined to the ground-state basin, while ANM-LD Path traversed the intervening region and, in the forward direction, reached the active basin.

## DISCUSSION AND CONCLUSION

The ANM-LD Path framework provides a physics-based and computationally efficient approach for exploring conformational transitions between distinct structural states, i.e. plausibly functional states, from experimental data or high-confidence predicted models. By coupling intrinsic collective motions from ANM with iterative all-atom minimization and LD refinement, the method generates connected trajectories of relaxed all-atom structures. This hybrid design allows the progression between end states to be guided by the protein’s intrinsic mechanical preferences while maintaining atomistic resolution at each step, so that transitions can be followed as continuous and physically interpretable processes.

Across the three systems compared with DL methods (AdK, SERCA1a, and AA1R), ANM-LD Path captures known functional motions while generating intermediate states consistent with their respective conformational transition mechanisms. The trajectories capture domain closure in AdK, large-scale cytosolic headpiece rearrangements in SERCA1a, and coordinated transmembrane helical shifts in AA1R. In all three systems, simulations were initiated from both end states. In AdK, the forward and reverse trajectories traversed distinct but adjacent regions of the landscape, consistent with the multiple transition routes reported for this system; in SERCA1a both directions followed closely corresponding routes, while in AA1R the reverse trajectory converged on an intermediate basin rather than fully returning to the inactive state in the projected coordinates. Comparing the two directions provides a useful internal consistency check: where they converge, the pathway is unlikely to be an artifact of the starting point, and where they differ, the difference itself is informative about the accessible routes. These results illustrate that the method can be applied to proteins of diverse sizes, architectures, and environments. For the four largest assemblies (NF1, A2M, DNA-PKcs, and CDC48), trajectories approached but did not reach the target within the 300-step limit (final Cα RMSD ∼2.6–7.4 Å), indicating that larger systems may require more steps or parameter adjustment. Additionally, the ANM-LD pathways for ABC transporters were previously studied experimentally as well as with respect to known knowledge on these systems further reinforce the potential of ANM-LD in the prediction of mechanistically plausible pathways (Yang et al., 2018; Acar et al., 2020; Ersoy et al., 2023).

A wide range of computational approaches has been developed to model conformational transitions, including geometric morphing, normal-mode perturbation, restraint-driven protocols, and minimum-energy or minimum-action methods. Many of these rely on predefined collective variables, interpolation schemes, or paths constructed at coarse-grained resolution, which can limit physical realism or bias the direction of motion. In contrast, ANM-LD Path determines the direction of progression at each step by projecting the instantaneous displacement between the current structure and the target state onto the ANM normal mode basis, selecting the modes that best capture this transition, without requiring predefined collective variables. The Cα-based ANM only guides the direction of each deformation; every step is followed by all-atom minimization and LD relaxation, so the resulting path is atomistic. The structure is then updated and the mode decomposition recomputed, allowing the pathway to adapt dynamically as the system evolves. This iterative coupling between mode-based guidance and all-atom relaxation distinguishes ANM-LD Path from ENM-based transition path methods such as eBDIMS2 and MinActionPath2, which connect two known end states at coarse-grained resolution without atomistic relaxation along the generated path, and from MD- or CV-based methods, which require explicit reaction coordinates or extensive sampling. As such, ANM-LD Path occupies a complementary space between coarse-grained normal-mode approaches and computationally intensive atomistic simulations, combining efficiency with mechanistic interpretability.

Comparisons with deep learning (DL)-based sampling highlight a distinction in how conformational ensembles are generated and represented. Many DL methods still produce collections of structures without an inherent ordering along a transition, although they can sample functional states and transitions beyond those captured by the ANM-LD studies examined here. As these methods continue to evolve, new approaches are also emerging to infer relationships and ordering among sampled conformations. In this context, ANM-LD Path still provides a complementary framework by generating continuous, physically grounded trajectories, offering a reference for ordering DL-generated conformers and assessing ensemble continuity and coverage along specific transitions.

Grouping the DL methods by sampling strategy helps interpret their behavior across the three systems. MD-informed models (AlphaFlow, BioEmu, Boltz-MD) differed in AdK, where BioEmu and Boltz-MD produced broad ensembles and AlphaFlow concentrated near the open basin; BioEmu gave the broadest coverage in SERCA1a, while all three remained largely confined to the inactive basin in AA1R. MSA-modification approaches (AFCluster, AFSample2, AFSample3) were more variable: AFSample2 sampled widely in AdK, AFCluster gave the broadest coverage in AA1R, and AFCluster could not be applied to SERCA1a because its alignment could not be clustered. Baseline predictors were the most localized: AF3 remained tightly clustered in all three systems, as did Boltz-2 in SERCA1a and AA1R, whereas Boltz-2 populated several separate regions of the AdK landscape. The most consistent observation across systems is a negative one: no method reliably reached the higher-energy end state. This was most pronounced for AA1R, where the active conformation was not sampled by any DL method despite being an experimentally determined structure, and where ANM-LD Path, started from the inactive structure, reached it. Conformations that are rare at equilibrium and sparsely represented in structural databases appear to remain difficult for models trained primarily on deposited structures; a regime where a physics-based pathway can be particularly informative.

### Mechanistic and Allosteric Insights

The intermediates generated by ANM-LD Path provide a physically interpretable representation of how structural changes may evolve along a conformational transition. By following intrinsic low-frequency modes that encode mechanically accessible directions of motion, the resulting pathways reveal collective rearrangements consistent with the protein’s topology and connectivity. Unlike methods that impose external geometric constraints or predefined reaction coordinates, ANM-LD identifies dominant directions of motion emerging from the system’s intrinsic mechanical properties. The resulting pathways also highlight residues, hinge regions, and domain interfaces involved in the conformational transition, helping pinpoint mechanistically important sites and generate hypotheses for mutagenesis or allosteric modulation.

The stepwise evolution of ANM-LD intermediates also enables visualization of structural changes along directions that are intrinsically meaningful to the protein. Although ANM-LD Path does not explicitly define collective variables, projections onto intrinsic modes can suggest low-dimensional descriptors of the essential degrees of freedom involved in the transition. These mode-informed descriptors can guide the selection or refinement of reaction coordinates for enhanced-sampling simulations, helping bridge normal-mode–based descriptions of conformational transitions with free-energy–based approaches.

### Advantages and Potential Applications

NM-LD Path combines computational efficiency, mechanistic interpretability, and accessibility. Its implementation as both a Python package and a Google Colab workflow allows non-expert users to perform exploratory analyses with minimal setup, while providing advanced users with flexibility for specialized applications. Potential applications include interpreting DL-generated ensembles in the context of physically grounded conformational pathways, integrating structural predictions with experimental data from SAXS, FRET, or cryo-EM, and identifying transient conformational states potentially involved in ligand binding and allosteric regulation.

### Limitations

Several limitations should be noted. The trajectories generated by ANM-LD Path represent physically plausible routes between two functional states rather than unique or exhaustive descriptions of the transition, and the method does not estimate the relative probability of the pathways it generates. This limitation is not specific to ANM-LD Path, as mode-guided approaches in general can yield alternative pathways between the same endpoints depending on the combinations of normal modes and parameter choices (Bogetti et al., 2026). Moreover, because the target structure is required as input, ANM-LD Path describes how a known conformational transition may proceed rather than predicting whether such a transition occurs.

For the four largest assemblies, the 300-step limit was reached before the early-stopping criterion was met, with final Cα RMSDs of ∼2.6–7.4 Å. Thus, the trajectories presented represent individual runs rather than systematically sampled pathway ensembles. Although the implicit-solvent LD refinement is computationally efficient, it does not explicitly capture solvent or membrane effects, which may be particularly relevant for systems such as AA1R. Furthermore, the structural quality of the generated intermediates was not systematically assessed. While a common parameter set was applicable across most systems, the need for a reduced cutoff radius for AA1R indicates that some parameter adjustment may be required for compact or membrane-embedded architectures.

Finally, the comparison with DL methods was limited to three systems and employed each method’s published protocol without modification. Therefore, these comparisons illustrate differences in sampling behavior rather than provide an exhaustive assessment of the relative capabilities of the methods.

### Future Directions

A key strength of ANM-LD Path lies in the intermediate conformations it generates, which can serve as versatile starting points for downstream applications, including docking, mutational analysis, and integrative modeling with experimental constraints. Future developments could incorporate these intermediates into hybrid computational pipelines and extend the framework to more complex systems, including protein–ligand and protein–nucleic acid assemblies. Another promising direction is the incorporation of ANM-derived collective motions into deep learning–based generative models, for example, as conditioning directions or mode-informed biases, to combine physically grounded descriptions of protein dynamics with data-driven conformational sampling. Further methodological advances, including enhanced-sampling strategies, automated parameter optimization, and machine learning approaches for identifying the most informative modes, could improve computational efficiency and broaden the range of conformational transitions accessible to the method.

### Concluding Remarks

ANM-LD Path provides an accessible, physics-based approach to generating continuous conformational transition pathways between known functional states, available through both a Google Colab notebook and a Python package. Applied to seven systems, it generated continuous bidirectional trajectories without predefined collective variables, reaching ∼1–2 Å Cα RMSD for the three smaller systems and ∼2.6–7.4 Å for the largest assemblies within the imposed step limit. Compared with nine deep learning–based sampling approaches, it addresses a complementary question: not simply which conformations a protein can adopt, but how it may move between them. By incorporating atomistic relaxation throughout pathway generation, ANM-LD Path provides physically interpretable intermediates that can help organize and contextualize DL-generated conformations.

## MATERIALS AND METHODS

### ANM-LD Methodology

ANM-LD combines intrinsic dynamics predicted by the Anisotropic Network Model (ANM) with short all-atom refinement cycles to generate directional conformational transition pathways between two known states. ANM provides low-frequency normal modes derived from the Hessian of a Cα-based elastic network (Atılgan et al., 2001), which approximate collective motions accessible to the structure. At each iteration, the difference vector between the current and target conformations is projected onto the ANM mode set, and the mode with the highest overlap is selected to guide deformation.

A small deformation is applied along this mode to generate a perturbed intermediate, which is then relaxed using energy minimization and short implicit-solvent Langevin Dynamics (LD) simulations. The refined structure serves as the starting point for the next cycle. Iterations continue until the RMSD to the target shows no improvement over a defined number of consecutive steps (early stopping) or a maximum number of steps is reached. Because LD relaxation introduces stochasticity, independent runs may generate alternative, parallel pathways reflecting feasible routes on the underlying energy landscape. Unless stated otherwise, runs used an ANM cutoff radius of 13 Å, a deformation factor of 0.6, early stopping after 20 steps without improvement, and a maximum of 300 steps; [LD settings: temperature, friction, number of steps per cycle, implicit-solvent model].

The ANM-LD algorithm proceeds through the following steps:

(i) Energy minimization of initial (I₀) and target (T₀) structures
(ii) ANM calculation on Cα coordinates of the current structure (Iᵢ), yielding 3N–6 modes
(iii) Optional restriction of mode pool
(iv) Identification of the ANM mode with maximal overlap with the displacement vector Dᵢ = T₀ – Iᵢ
(v) Generation of a perturbed structure Iᵢ,□ by deformation along the selected mode with a predefined deformation factor (DF)
(vi) All-atom minimization of Iᵢ,□
(vii) Short implicit-solvent LD simulation yielding the relaxed structure Iᵢ,□,sim
(viii) RMSD evaluation relative to T₀; if not converged, set Iᵢ₊₁ = Iᵢ,□,sim and repeat
(ix) Extraction of the full transition pathway and the set of selected modes

### ANM-LD Path Implementation: Google Colab Workflow and Python Package

We provide ANM-LD Path as both a Google Colab notebook and a standalone Python package, enabling flexible usage either through a browser-based environment without local installation or via a locally installed Python package for advanced customization. The implementation supports monomeric and multimeric proteins, including temperature, number of ANM modes, deformation factor (DF), and the number of minimization and Langevin dynamics (LD) steps. The workflow automatically aligns initial, and target structures, constructs the Cα-based elastic network for ANM calculations, and performs iterative all-atom refinement using AMBER or OpenMM through energy minimization and implicit-solvent Langevin dynamics. This integration enables efficient exploration of collective motions while restoring atomistic structural consistency at each step. This dual-access design lowers the barrier for non-expert users while maintaining methodological transparency and extensibility for advanced applications.

#### Input Requirements

ANM-LD Path requires initial and target conformations with consistent residue numbering and ideally no missing residues. Structures should be provided as all-atom PDB or mmCIF files and, where necessary, preprocessed to ensure completeness in the regions of interest and appropriate protonation.

#### Output

For each simulation, ANM-LD Path generates the transition pathway as PDB files, along with visualization outputs and diagnostic analyses. These may include RMSD progression, mode overlaps, and other metrics characterizing the pathway. In the Google Colab implementation, outputs are packaged into a downloadable archive, ensuring reproducibility and a self-contained record of each simulation.

### Deep Learning-Based Conformational Sampling Methods

To contextualize the directed transition pathways generated by ANM-LD Path within the conformational space sampled by recent deep learning (DL)-based approaches, we compared intermediates from ANM-LD Path against ensembles generated by nine such methods. All methods were run following the protocols described by their respective authors, without modification. Eight of them can be grouped according to their underlying strategy: (i) baseline structure predictors applied without diversity enhancement — AlphaFold3 (Abramson et al., 2024) and Boltz-2 (Passaro et al., 2025); (ii) modification of multiple sequence alignment (MSA) inputs — AFCluster (Wayment-Steele et al., 2024), AFSample2 (Kalakoti and Wallner, 2025), and its AlphaFold3 implementation, AFSample3 (Kalakoti and Wallner, 2026); and (iii) generative models informed by molecular dynamics (MD) data — AlphaFlow (Jing et al., 2024), BioEmu (Lewis et al., 2025), and the MD-conditioned mode of Boltz-2 (Boltz-MD; Passaro et al., 2025). CFold (Bryant & Noé, 2024), which shares the AlphaFold2 architecture but is trained on a conformational split of the PDB that withholds alternative conformers, is described separately below.

### Baseline Structure Predictors

AlphaFold3 (Abramson et al., 2024) and Boltz-2 (Passaro et al., 2025), and an open-source implementation of the AlphaFold3 architecture, were used as baseline predictors representing the dominant structural state of each protein. While these models achieve high accuracy for dominant conformations, they are not designed to capture conformational heterogeneity; the variability observed across independent runs reflects stochastic sampling rather than systematic exploration of alternative functional states. More broadly, AlphaFold predictions are best interpreted as structural hypotheses rather than complete representations of conformational landscapes, as ligand binding, covalent modifications, and environmental context remain only partially modeled, and conformational diversity beyond the dominant state is not explicitly encoded (Terwilliger et al., 2024). These baselines provide reference points for interpreting the distributions generated by the diversity-enhancing approaches described below.

### MSA Modification Strategies

AFCluster (Wayment-Steele et al., 2024) introduces conformational diversity by clustering sequences within the input MSA and generating a separate AlphaFold2 prediction for each cluster, exploiting the idea that distinct evolutionary contexts can bias the network toward alternative structural states. AFCluster was applied on the AlphaFold2 platform following the original protocol. For SERCA1a, the MSA could not be clustered successfully, and no predictions were obtained for this system.

AFSample2 (Kalakoti and Wallner, 2025) promotes conformational diversity by perturbing the MSA during inference: A fraction of MSA columns is randomly masked as unknown residues, and dropout — normally active only during training — is applied at inference time to further increase structural variability. AFSample3 (Kalakoti and Wallner, 2026) is the AlphaFold3 implementation of this strategy released by the same authors, in which column-wise MSA masking is retained without inference-time dropout. Both were applied following their published protocols.

### MD-Informed Generative Models

BioEmu (Lewis et al., 2025) is a generative deep learning framework trained on molecular dynamics trajectories to approximate equilibrium conformational ensembles, producing large structural ensembles (up to ∼10,000 conformations per system). BioEmu outputs Cα-only representations; full-atom structures can be reconstructed via MD-based relaxation protocols provided by the authors. It does not report confidence metrics for the predicted structures.

AlphaFlow (Jing et al., 2024) reformulates AlphaFold2 as a flow matching–based generative model, fine-tuned on MD-derived data to sample conformational ensembles rather than single structures. Like BioEmu, it does not report confidence metrics for individual predictions.

Boltz-2 additionally supports conditioning on the source of the target structure — for example X-ray crystallography, cryo-EM, or MD — allowing the model to be prompted for an MD-like conformational sample rather than a single predicted structure. We refer to this mode as Boltz-MD. Conceptually it parallels AlphaFlow in leveraging MD data, though it differs in architecture; the authors report broadly comparable behavior between the two.

### A Model Trained on a Conformational Split of the PDB

CFold (Bryant & Noé, 2024) shares the AlphaFold2 architecture but differs in how it is trained. Because nearly all multi-conformation structures in the PDB have been seen by existing structure prediction networks during training, it is difficult to establish whether an alternative conformation is genuinely predicted or recalled. To address this, CFold is trained on a conformational split of the PDB in which alternative conformers are withheld from the training partition and reserved for evaluation. Conformational diversity is then generated at inference through MSA clustering and dropout. Unlike AlphaFlow, BioEmu, and Boltz-MD, CFold does not incorporate MD-derived data.

### General Protocol Notes

Templates were not provided in any run to avoid biasing predictions toward known endpoint structures and to maximize conformational diversity. MSAs for the MSA-based approaches (AFCluster, AFSample2, AFSample3) were generated using standard pipelines and subsequently modified according to each published protocol prior to inference.

The resulting conformational ensembles were projected onto the same system-specific low-dimensional spaces used for the ANM-LD Path trajectories, defined for each system where it is introduced in the Results section. Comparisons focused on how the regions of the landscape populated by each method in comparison with the ANM-LD predicted pathways.

## DATA AVAILABILITY STATEMENT

ANM-LD Path is freely available and does not require licensed software; all operations rely on open-access modules and tools. It can be run in the browser through Google Colab (https://colab.research.google.com/github/ahmedselim2017/anmld_python/blob/main/notebook/anmld.ipynb) and is available as a Python package on GitHub (https://github.com/ahmedselim2017/anmld_python) under the GNU General Public License v3.0.

